# Histone H4 tail-DNA condensates show acetylation-dependent viscoelastic coupling to single DNA mechanics

**DOI:** 10.64898/2026.12.14.774003

**Authors:** Ritika Gupta, Anurag Singh, Sean Yang, William Brown, Taranpreet Kaur, Ibraheem Alshareedah, Joseph L. Basalla, Erin F. Hammonds, Emma A. Morrison, Davit A. Potoyan, Priya R. Banerjee

## Abstract

Histone tails encode epigenetic information through post-translational modifications (PTMs) that help organize chromatin into transcriptionally permissive and repressive domains. These intrinsically disordered, polycationic tails bridge DNA and nucleosomes, and their interactions with DNA can drive chromatin phase separation. Here, we combine experiments and multiscale simulations to determine how acetylation of histone H4 at lysine 16 (H4K16ac) affects chromatin condensation and mechanics. H4K16ac lowers the upper critical solution temperature for phase separation in both nucleosome core particle (NCP) and isolated H4 tail–DNA systems. Nanoscale rheology shows that both types of condensates are predominantly viscous viscoelastic fluids and that H4K16ac weakens their viscoelastic response. Atomistic simulations suggest a molecular basis for these changes, showing that acetylation favors H4 tail–tail interactions at the expense of tail–DNA contacts. Consistent with this shift, single-molecule mechanosensing reveals that H4K16ac reduces the force generated during H4 tail–mediated condensation of an individual DNA molecule by more than half. Together, these findings show how acetylation at a single lysine tunes the mechanics of chromatin-associated assemblies across scales, from the condensation force on one DNA molecule to the viscoelastic response of condensates.

## INTRODUCTION

Genomic DNA stores the genetic information of eukaryotes and is compacted at multiple levels, resulting in a hierarchical chromatin architecture inside the cell nucleus (1-4). The first level of compaction involves negatively charged DNA spooled over positively charged histone protein octamers to form a nucleosome array resembling a “bead on a string” architecture (5, 6). The nucleosomal arrays can further fold into more complex nanoscale structures depending on the divalent Mg^2+^ concentrations (7, 8). Regulatory proteins, including pioneer factors, polycomb group proteins, and loop extrusion factors, play fundamental roles in regulating DNA compaction and gene expression (5, 9, 10). Post-translational modifications (PTMs) in the disordered tails of histone proteins serve as an epigenetic mechanism to regulate chromatin organization and dynamics (11, 12). They also serve as markers of functionally-distinct chromatin compartments (13, 14). For example, methylation of Histone H3 at lysine 9 is recognized by chromodomains of heterochromatin protein 1 (HP1) and leads to further compaction to form heterochromatin (15). On the other hand, bromodomain-containing co-activators such as BRD4 access the acetylated lysine 16 of histone H4 and activate transcription (16). H4K16-Ac also has a direct effect on chromatin organization (17). In reconstituted nucleosome arrays, acetylation at this single site inhibits array folding and reduces interactions between arrays (18). Because acetylation neutralizes the positive charge of K16 within a basic segment of the H4 tail that contacts nucleosomal DNA, H4K16ac could alter how the tail interacts with DNA (19). These effects illustrate how histone-tail PTMs can help establish chromatin compartments with different degrees of compaction, from generally compact, transcriptionally repressed heterochromatin to more accessible euchromatin (3). Differences in local chromatin compaction may give rise to distinct material properties across spatially separated chromatin compartments, providing mechanical cues that regulatory proteins could sense to modulate gene expression (20-22).

Recently, phase separation has emerged as a key model for understanding the mesoscale organization of chromatin. In vitro, both nucleosomal arrays (23) and nucleosome core particles (NCPs) (24) can undergo phase separation under physiologically relevant concentration and salt conditions. Reconstituted chromatin droplets displayed liquid-like behavior, including fusion and recovery of fluorescence after photobleaching (23, 25). At the molecular level, multivalent interactions between disordered histone tails and DNA help drive phase separation (23, 24). The properties of the resulting condensates depend on both chromatin architecture and biochemical modifications. Nucleosome spacing tunes chromatin condensate stability and nucleosome mobility (26), while CpG methylation increases condensate viscoelasticity and reduces internal mobility (27). In reconstituted H1 tail–DNA condensates, phosphorylation of the H1 tail alters condensate organization and reduces its partitioning into the dense phase (28). Variation in the H1 tail sequence also tunes DNA condensation and condensate properties (29). Among the core histones, the H4 tail is particularly important for chromatin phase separation, as neutralizing its basic patch (residues 16–20) weakens condensation (23). Acetylation of H4 lysine16 (H4K16ac) counteracts chromatin compaction (18, 30-33). Molecular simulations suggest that H4K16ac reduces the conformational heterogeneity of the H4 tail (34), makes it more rigid (35, 36), and weakens tail-DNA interactions (37, 38). Experiments on H3 tail peptide-DNA systems also demonstrated that PTMs can modulate phase separation propensity in a sequence- and site-dependent manner (39). Complementary work with NCPs showed that the identity and position of basic residues in the H3 tail tune both the phase boundary and condensate viscosity (40). Together, these studies raise the question of how a single modification, H4K16ac, affects the force generated during condensation of an individual DNA molecule and the viscoelastic response of mesoscale condensates.

To address this question, we examined phase behavior and material properties in two systems: nucleosome core particles bearing the acetylation-mimicking H4K16Q substitution and a minimal system of DNA and site-specifically acetylated H4 tail peptides. This comparison allowed us to test whether the effects on nucleosome condensate mechanics also emerge in isolated tail–DNA assemblies. We paired nanoscale rheology with an optical tweezer assay that measures the force generated as an individual DNA molecule condenses. We then ask whether a shift in the balance between tail–DNA and tail–tail contacts could account for the mechanical effects of H4K16ac. This multiscale approach allows us to test whether a site-specific histone modification that changes the force generated during single-DNA condensation also alters the viscoelastic response of mesoscale condensates.

## RESULTS

### Acetylation alters the formation and material properties of NCP condensates

Previous studies have suggested that multivalent electrostatic interactions between intrinsically disordered terminal regions of the histone proteins (i.e. the histone tails) and DNA drive nucleosome phase separation in vitro (23-25). To quantitatively map the phase diagram of NCP condensates, we subjected a series of NCP samples at varied concentrations to heating and cooling cycles utilizing temperature-controlled microscopy (41) (**Fig. 1a**). These experiments are suitable for quantifying the enthalpic (chain-chain interactions) and entropic (solvent-mediated interactions) contributions governing phase separation of macromolecular mixtures. In systems where phase separation is driven by enthalpy, condensates form below a system-specific temperature known as the upper critical solution temperature (UCST) (42). Conversely, in systems where phase separation is dominated by desolvation entropy, a lower critical solution temperature (LCST) is identified above which the mixture undergoes phase separation (43). We find that the unmodified NCP undergoes a reversible UCST-type phase transition in the presence of KCl and MgCl_2_. Upon cooling a homogeneous sample of 20 µM unmodified NCP from 37 °C, we found phase separation occurring at 22.3 ± 1.5 °C (T_Phase_; **Fig. 1b, Supplementary video 1**). At the same concentration, H4 K16Q NCP did not form any visible droplets when cooled to 10.5 °C (**Fig. S1, Supplementary video 2**). Since the onset temperature for phase separation depends on macromolecular concentration, we tested the phase separation propensity of the H4 K16Q NCP sample at higher concentrations. Bright-field microscopy of a 40 µM H4 K16Q NCP sample, a 2-fold higher concentration than the unmodified NCP sample, revealed a T_Phase_ of 11.4 ± 1.4 °C (**Fig. 1c, Supplementary video 3**). We next conducted a series of concentration-dependent T_Phase_ measurements of unmodified and H4 K16Q NCP samples and used the data to plot phase diagrams (**Fig. 1d**). These data clearly show that the two-phase coexistence line of NCP samples is markedly shifted to a substantially higher concentration for the H4 K16Q variant, indicating a decrease in the phase separation driving force due to the acetylation-mimicking mutation at the H4 K16 site.

**Figure 1.**
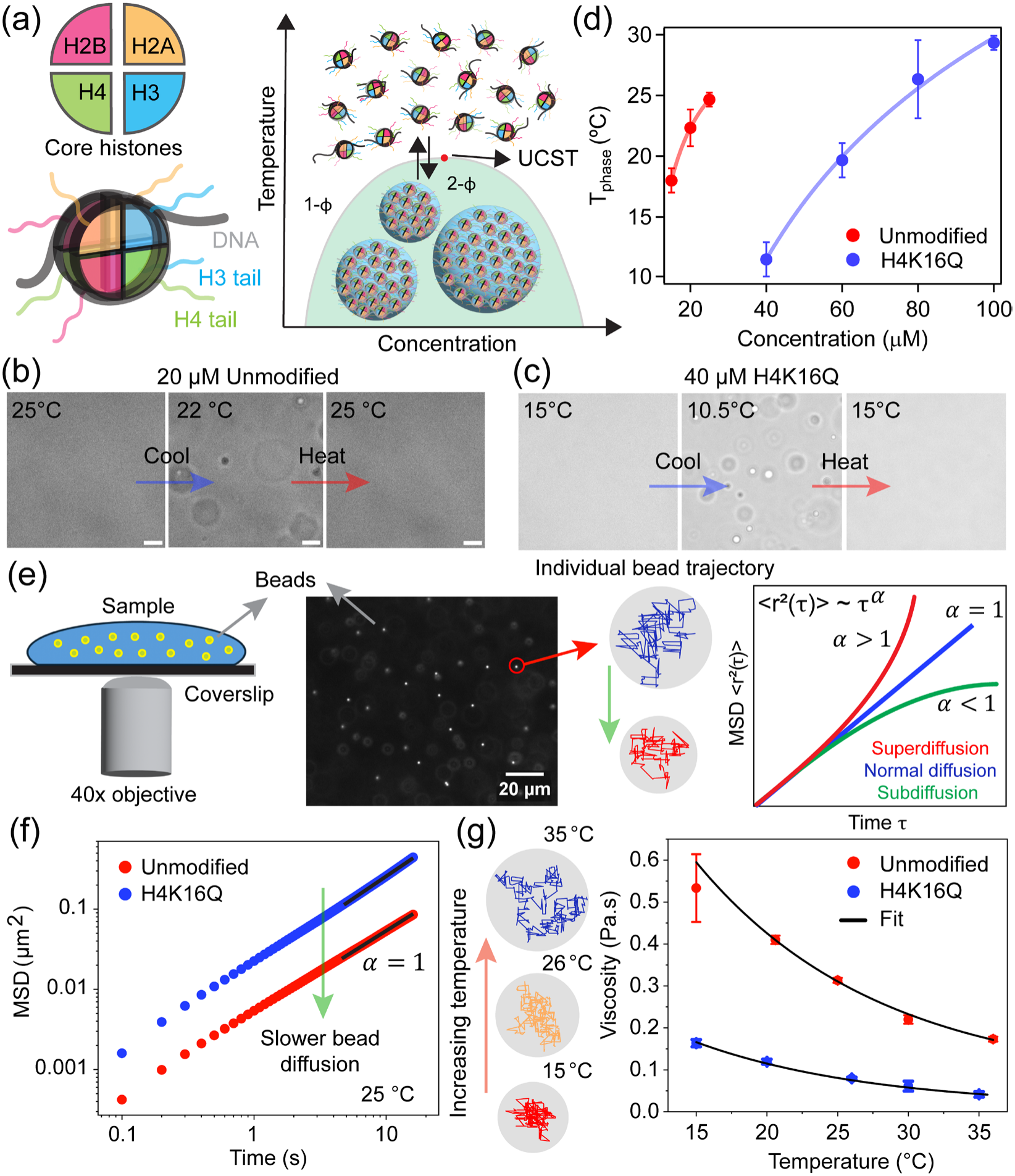
Temperature-dependent phase separation and material properties of nucleosome core particles. (a) Schematic representation of core histones and nucleosome core particles (NCPs) with DNA and histone tails indicated. The schematic also shows a UCST-type phase diagram for NCPs. (b) Snapshots captured using bright-field microscopy of 20 µM unmodified, wild-type (WT) NCP, and (c) 40 µM H4 K16Q variant of NCP showing reversible phase separation upon cooling and heating in a buffer containing 20 mM MOPS, 0.1 mM EDTA, 150 mM KCl, and 2 mM MgCl_2_. (d) Variation of T_Phase_ as a function of concentration for unmodified NCP and H4 K16Q variant. The solid lines are guide to the eye. (e) Schematic of video particle tracking (VPT) nanorheology of 1 µm beads inside NCP condensates. Representative individual bead trajectories for the condensates formed by the H4 K16Q variant (trajectory in blue) and unmodified NCP (trajectory in red). The green arrow indicates slower bead motion inside unmodified NCP compared to H4 K16Q variant condensates. The right panel shows a schematic of the mean square displacements (MSDs) corresponding to superdiffusive, normal diffusion, and subdiffusive bead motion described with the diffusivity parameter α. (f) MSD profiles of beads within unmodified and H4 K16Q NCP condensates at 25 °C. The shift of the MSD towards a lower value suggests slower bead motion. (g) Estimated viscosity as a function of temperature for unmodified and H4 K16Q NCP condensates fitted with the Arrhenius equation (solid line). The individual bead trajectories represent the representative trajectories for the H4 K16Q at 15 °C (red), 26 °C (orange), and 35 °C (blue), respectively. All the measurements were repeated using at least three independently prepared samples. Error bars represent the standard deviation from the mean.

The phase-separation driving force for systems displaying UCST-type transitions is determined by sequence-specific inter-molecular interactions, which also govern the dynamical properties of the dense phase (44, 45). Our observation that a single lysine acetylation weakens the thermal stability of NCP condensates prompted us to ask whether the material properties of NCP condensates are altered by the H4 K16Q mutation. To address this question, we employed Video Particle Tracking (VPT)-based nanoscale rheology (46, 47) and measured the temperature-dependent viscosity of condensates formed by 200 µM unmodified and H4 K16Q NCP samples (**Fig. 1e**). At 25 °C, the mean squared displacement (MSD) of 200-nm polystyrene beads was approximately threefold higher in H4K16Q NCP condensates than in unmodified NCP condensates, indicating greater tracer mobility (**Fig. 1f**). Analysing these MSD profiles, we found that the viscosity of unmodified and H4 K16Q NCP condensates at 25 °C were 0.313 ± 0.006 Pa.s and 0.079 ± 0.003 Pa.s, respectively. The viscosity of both the unmodified and H4 K16Q NCP condensates shows a systematic decrease with increasing temperature, which can be well described by the Arrhenius law of viscosity (46), represented by a solid line in **Fig. 1g**. Importantly, at any given temperature, the viscosity of unmodified NCP condensates is ∼4 fold higher than for H4 K16Q condensates. The lowering of viscosity and UCST of NCP condensates due to K16Q mutation collectively suggests that the thermodynamic driving force for phase separation is coupled to the dynamical properties of the dense phase, which are affected by this acetylation-mimicking mutation.

### Phase separation driving force and viscoelastic dynamics of H4 tail−DNA condensates show correlated changes upon acetylation of H4K16

Since the phase separation driving force of the NCP condensates depends on the tail-DNA interactions (23), we further investigated a model heterotypic condensate-forming system composed of a 25-amino-acid-long H4 tail peptide with or without H4K16ac modification (Ac-H4N and H4N, respectively) and 147-bp Widom 601 DNA, the same DNA sequence used to form the NCPs (**Fig. 2a, Supplementary Table S1**). Solution turbidity measurements (via absorbance at 350 nm) and fluorescence microscopy at varying DNA-to-peptide ratios revealed reentrant phase behavior (48), where phase separation of H4N was only favored within a narrow window of mixture composition (**Fig. 2b**). Importantly, we observed reduced phase separation of Ac-H4N−DNA mixtures under identical buffer conditions and salinity (**Fig. 2b**). To test how K16 acetylation affects the salt sensitivity of H4N–DNA condensates, we titrated NaCl at fixed peptide and DNA concentrations and monitored phase separation by turbidity and fluorescence microscopy at a fixed DNA and H4N peptide composition (200 μM peptide; 1 μM DNA; **Fig. 2c**). As NaCl concentration increased, turbidity declined more sharply for Ac-H4N–DNA than for unmodified H4N–DNA. By microscopy, Ac-H4N–DNA condensates were no longer readily detectable at 90 mM NaCl, whereas H4N–DNA condensates remained visible at 120 mM and were largely absent at 150 mM. Thus, K16 acetylation lowered the apparent critical salt concentration for condensation substantially under these conditions, consistent with weakened electrostatic interactions between the H4 tail and DNA.

**Figure 2.**
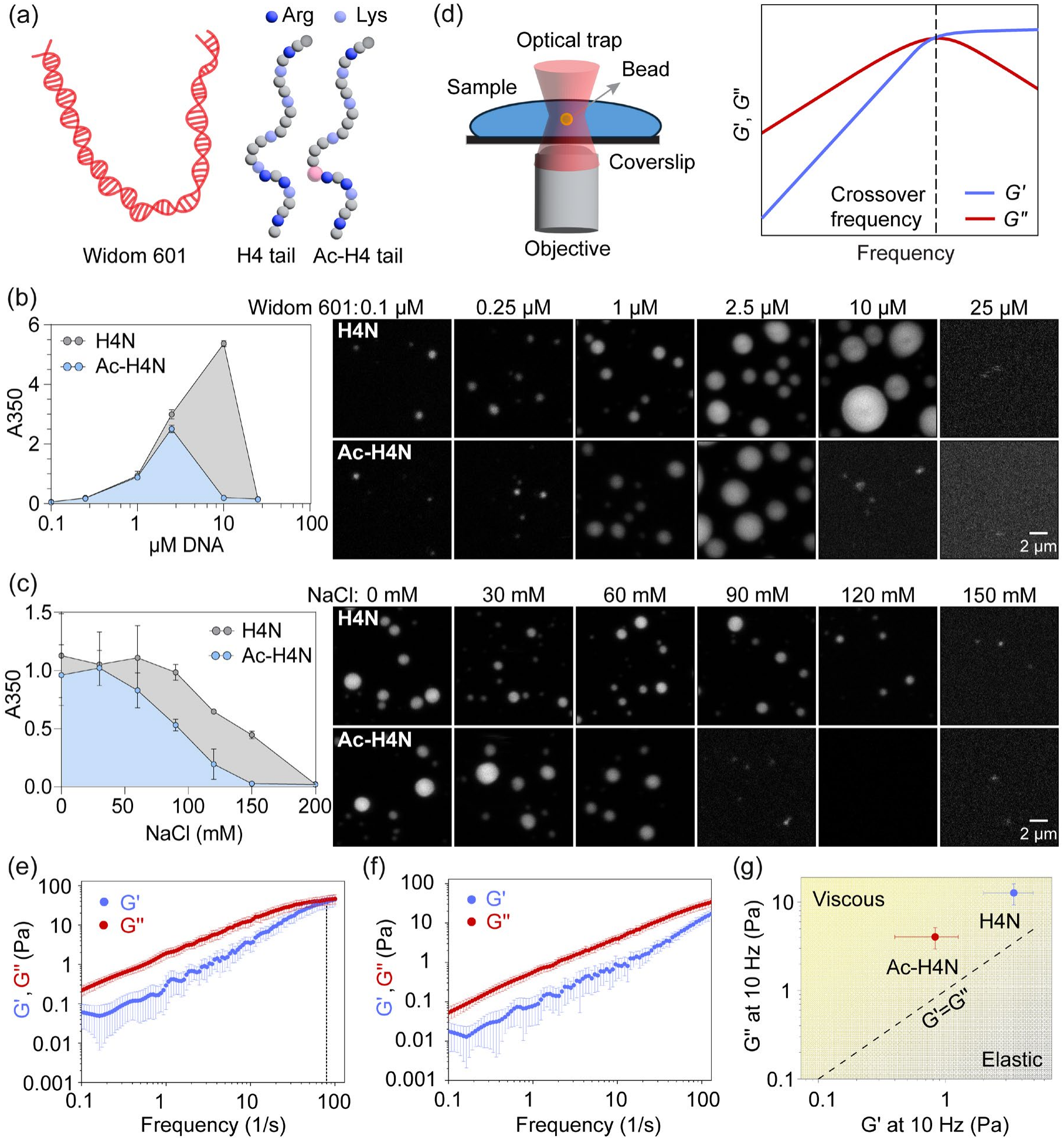
Effect of acetylation on phase separation propensity and material properties of Histone H4 tail-DNA condensates. (a) Schematic representation of Widom 601 DNA and the H4 and Ac-H4 tail peptides. (b) Solution turbidity at 350 nm for samples containing varying DNA concentrations and 200 µM unmodified or K16-acetylated H4 tail peptide, and corresponding fluorescence micrographs of the condensates were acquired after adding DAPI to each sample at a final concentration of 0.01 mg/mL. All measurements were performed in buffer containing 50 mM NaCl, 10 mM MOPS, and 1 mM EDTA. (c) Solution turbidity at 350 nm as a function of NaCl concentration for unmodified and K16-acetylated H4 tail peptides at a fixed peptide-to-DNA ratio, with corresponding fluorescence micrographs. (d) A schematic showing the optical-tweezer-based microrheology setup used for determining the frequency-dependent storage and loss moduli for H4N-DNA and Ac-H4N-DNA condensates. Schematically, elastic and loss moduli are represented with the dotted vertical line signifying the cross-over frequency. (e-f) Average frequency-dependent storage and loss modulus of (e) H4N-DNA and (f) Ac-H4N-DNA condensates. The vertical dotted line in (e) denotes the cross-over frequency from a dominantly viscous to a dominantly elastic state. (g) A material state diagram showing the values of the viscoelastic moduli of H4N/DNA and Ac-H4N/ DNA condensates at 10 Hz. The dashed line represents the frequency at which storage and loss moduli are equal. The area above the dotted line corresponds to a material of dominant viscous behavior while below it is elastically dominated at this frequency. All the measurements were repeated using at least three independently prepared samples. Error bars represent the standard deviation from the mean.

To probe the concomitant effect on the dynamical properties of peptide-DNA condensates due to K16 acetylation, we employed passive micro-rheology using optical tweezers (pMOT) (49) to extract frequency-dependent storage (G’) and loss (G’’) moduli of H4N tail peptide-DNA condensates (**Fig. 2d**). The viscoelastic moduli of both H4N- and Ac-H4N−DNA condensates show characteristic features of a Maxwell fluid, which has dominant viscous behavior at low frequency (frequency < 10 Hz) and elastic behavior at high frequency (frequency ≥ 100 Hz) (**Fig. 2e-g**). The inverse of the frequency at which the storage and loss moduli intersects gives the terminal relaxation time of the viscoelastic network, which is ∼ 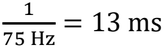 for condensates formed by the unmodified tail peptide (**Fig. 2e**). Repeating pMOT measurements with condensates formed by Ac-H4N peptide revealed a reduced viscoelastic response (**Fig. 2f**), with the terminal relaxation time shorter than 10 ms. This is quantitatively represented in a material state diagram, showing that at a given frequency of 10 Hz, the storage and loss moduli of H4N peptide−DNA condensates are higher than Ac-H4N−DNA condensates (**Fig. 2g**), indicating that acetylation reduces both the elastic and dissipative responses at this frequency.

### An optical tweezer-based mechanosensing approach measures peptide sequence-dependent condensation forces on single DNA molecules

Owing to their viscoelastic nature, condensates can exert forces on chromatin, potentially regulating its structure and mechanical properties (50). We next asked whether sequence-dependent changes in the bulk material properties of condensates are reflected in the forces generated during the compaction of individual DNA molecules. To address this question, we probed peptide-DNA co-condensation at the single-DNA level by employing a single molecule mechanosensing (SMM) approach (51, 52). We reasoned that a minimal system comprising DNA and short cationic polypeptides would allow us to systematically investigate the relationship between peptide sequence, condensate viscoelasticity, and DNA condensation force without the added molecular and structural complexity of nucleosomes.

In this assay, which utilizes a dual-trap optical tweezer coupled with correlative fluorescence microscopy, we used genomic DNA of bacteriophage λ (λ-DNA) as a model DNA substrate. A single λ-DNA molecule was tethered between two optically-trapped beads via biotin-streptavidin conjugation. The assay was performed in a microfluidic chamber containing multiple laminar flow channels (**Fig. S2**). A detailed description of the assay is provided in the **Methods section**. The single DNA tether under tension was subsequently moved to a channel containing positively-charged polypeptides that form co-condensates with nucleic acids with tunable viscoelastic properties (53, 54). To first establish whether bulk condensate viscoelasticity correlates with single-molecule condensation force, we selected three previously characterized cationic repeat polypeptides, (KGKGG)_5_, (RGRGG)_5_, and (RGYGG)_5_. These peptides provide a well-defined sequence space in which the chemical identity of the constituent residues tunes peptide–nucleic acid interactions and the emergent material properties of their co-condensates. In particular, their nucleic acid co-condensates exhibit viscosities spanning two orders of magnitude, from 0.4 Pa·s to 40 Pa·s (53). Previous molecular simulations established that (KGKGG)_5_ and (RGYGG)_5_ are the weakest and strongest nucleic acid binders, respectively, whereas (RGRGG)_5_ exhibits intermediate binding strength (49). Together, these peptides provide a model system for testing how sequence-encoded differences in molecular interactions and bulk condensate material properties manifest in the forces generated during single-DNA condensation.

The force-displacement (FD) curve of a single λ-DNA (**Fig. 3a-b**) follows the extensible Worm-like chain (WLC) model (55)

**Figure 3.**
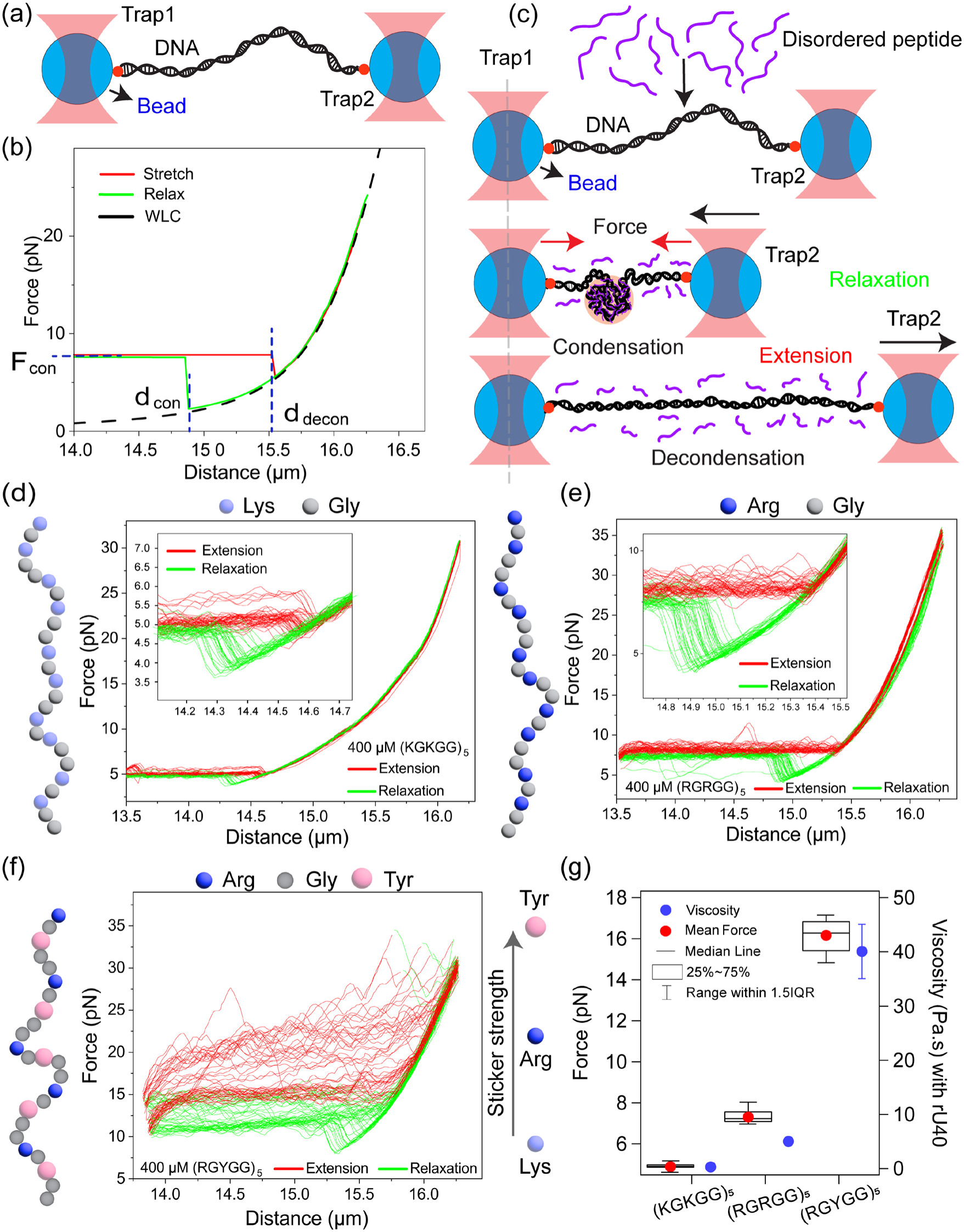
Peptide sequence tunes the force generated during single-DNA condensation. (a) A schematic of single-molecule condensation force measurement using a dual-trap optical tweezer. A single biotinylated λ-phage DNA is tethered between two optically trapped streptavidin-coated beads. (b) Force–distance (FD) curves of a single λ-phage DNA molecule tethered between two optically trapped beads, showing condensation during relaxation and decondensation during stretching. The black dotted line represents the ideal WLC model. The blue dotted line intersecting the distance axis represents the extensions at the onset of condensation during relaxation and decondensation during stretching as *d*_*con*_ and *d*_*decon*_, respectively (56). The intercept on the force axis represents the condensation force, *F*_*con*_. (c) Schematic representation of the condensation and decondensation events when the DNA is relaxed and extended, respectively, in the presence of disordered peptides. FD curve of the same DNA in the presence of (d) (KGKGG)_5_, (e) (RGRGG)_5_, and (f) (RGYGG)_5_. The insets in (d) and (e) show a zoomed-in view of the FD curves near the respective transition points. (g) Comparison of single-DNA condensation forces for the three peptides (*left axis*) with previously reported viscosities (49) of condensates formed by the same peptides with U_40_ RNA (*right axis*). All the measurements were repeated using at least three independently prepared samples. Error bars represent the standard deviation from the mean.

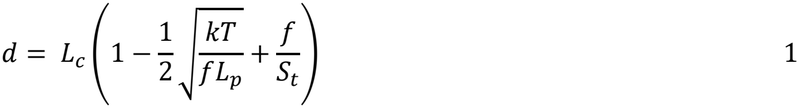

Where, *d* is the DNA end-to-end extension, *f* is the applied force, and *kT* is the thermal energy (4.11 pN·nm at room temperature). For λ-DNA, we used a contour length *L*_*c*_ = 16.5 µm, a persistence length *L*_*P*_ = 56 nm, and a stretch modulus *S*_*t*_ = 1500 pN. By cycling the same DNA molecule through relaxation and stretching in the presence of a disordered peptide, we can resolve the onset and reversal of condensation and directly measure the force sustained during condensation (**Fig. 3c**). Upon condensate formation, the condensate sequesters DNA until the tension in the flanking DNA segments reaches the condensation force. Further decreasing the bead separation drives additional DNA incorporation into the condensate while maintaining a constant tension in the flanking segments. In contrast to the DNA-alone sample, we find that relaxing a fully-stretched DNA molecule under tension (end-to-end distance of 16.5 µm) in the presence of (KGKGG)_5_ peptide produces a upward transition in the FD curve due to a sudden increase in force at an end-to-end distance of 14.34 ± 0.15 µm (**Fig. 3d, Fig. S3A**). As the beads moved closer together, the force remained at 4.89 ± 0.13 pN, forming a plateau that we identify as the single-DNA condensation force. On re-extension, the condensate dissolved abruptly at 14.58 ± 0.08 µm. We denote the extensions at the onset of condensation during relaxation and decondensation during stretching as *d*_*con*_ and *d*_*decon*_, respectively (Supplementary Table S2). Repeated cycles reproduced these transitions on the same DNA molecule, allowing us to compare both the transition extensions and the condensation force across peptide sequences.

Substituting arginine for lysine in the repeat peptide, from (KGKGG)_5_ to (RGRGG)_5_, increased the condensation force to approximately 7.5 pN and shifted *d*_*con*_ and *d*_*decon*_ to 14.85 ± 0.21 µm and 15.42 ± 0.12 µm, respectively (**Fig 3e, Fig. S3B**). With (RGYGG)_5_ peptide, single-DNA condensation was more variable across cycles (**Fig 3f, Fig. S3C**), yet the condensation force reached 16.16±0.89 pN, the highest among the three peptides (**Fig. 3g**). Thus, the force sustained during condensation of a single DNA molecule varied more than threefold across the three peptide sequences. This sequence dependence provides a direct mechanical readout at the single-DNA level and suggests a positive relationship between single-DNA condensation force and the bulk viscoelastic response of peptide–DNA condensates (**Fig. 3g**).

### H4K16 acetylation reduces the force generated during single-DNA condensation

Having found that K16 acetylation reduces the bulk viscoelastic response of H4 tail–DNA condensates (**Fig. 2**), we used single-molecule mechanosensing (SMM) to test whether this modification also reduces the force generated during condensation of an individual DNA molecule. To visualize condensate formation during compaction, we repeatedly stretched and relaxed tethered λ-DNA in the presence of 5 nM YOYO-1, a DNA bis-intercalating dye (57), and 100 µM unmodified H4N or K16-acetylated H4N (Ac-H4N). With unmodified H4N, nanoscale condensates appeared as the DNA relaxed, dissolved upon stretching, and reappeared upon subsequent relaxation (**Fig. 4a**, top panel). With Ac-H4N, no condensates were resolved by fluorescence microscopy over the same stretch–relaxation cycles (**Fig. 4a**, bottom panel). Force–displacement curves nevertheless revealed a measurable condensation force for Ac-H4N. The force decreased from 16.79 ± 5.16 pN for H4N to 7.2 ± 2.05 pN for Ac-H4N (**Fig. 4b– d, Fig. S4**). We note that during relaxation, the force rose more gradually with H4N than with (KGKGG)_5_ or (RGRGG)_5_ (**Figs. 3d,e and 4b**). Abrupt force increases have been observed during spermine-induced DNA toroid formation (51), raising the possibility that the more gradual rise with H4N reflects less ordered DNA packing. Resolving the packing geometry would require structural measurements. Thus, acetylation at a single lysine reduced the force generated during H4 tail–DNA co-condensation by more than half, an effect the mechanical assay resolved even in the absence of visible condensates.

**Figure 4.**
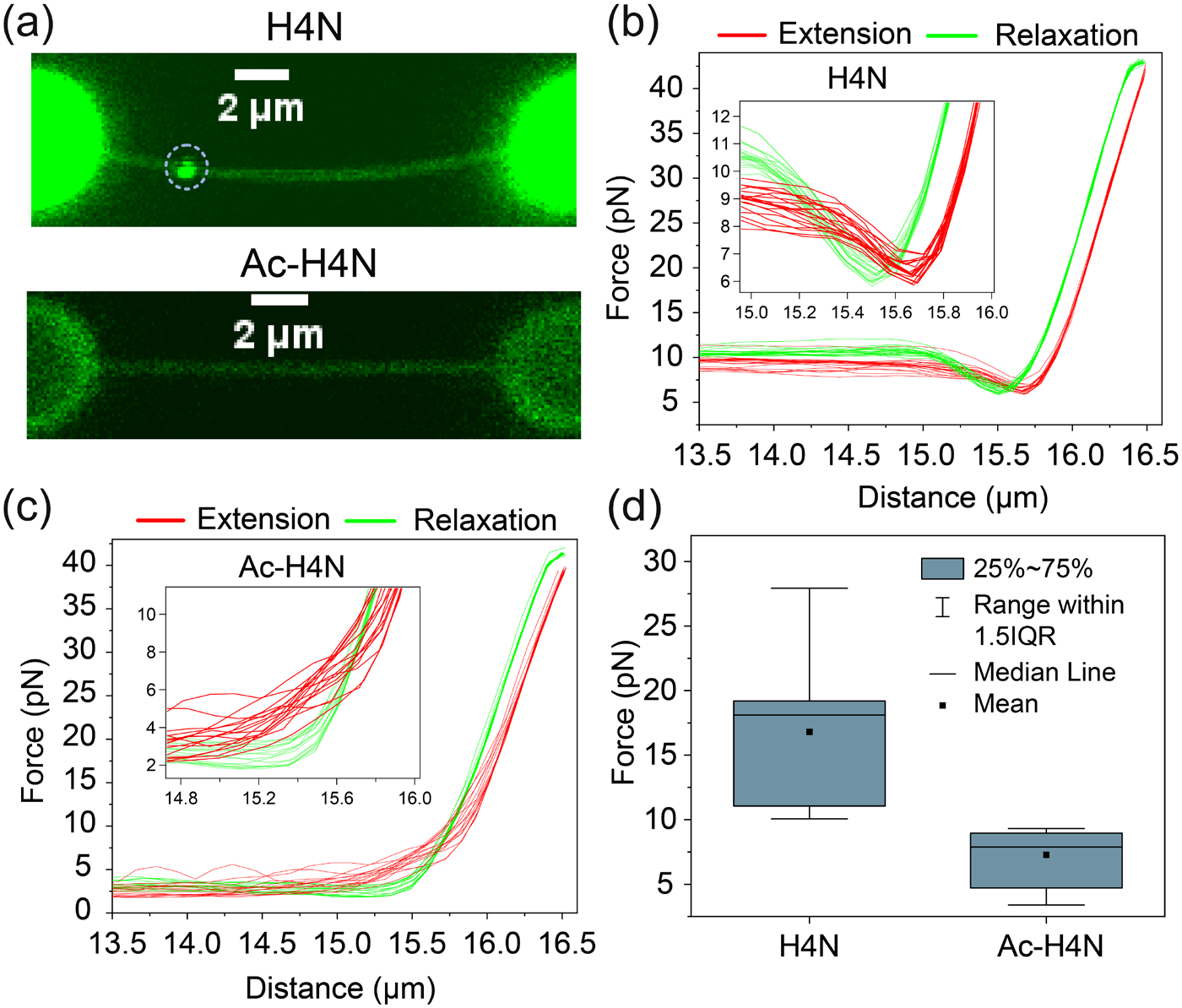
Acetylation reduces the force generated by histone-tail DNA co-condensation. (a) Two-dimensional fluorescence scan of a single λ-DNA tethered between two optically trapped polystyrene beads reveals single-molecule condensation of the DNA strand in the presence of H4N peptide (bright foci, highlighted in a dotted white circle). Condensate formation was not observed in the presence of Ac-H4N (bottom). DNA was visualized using YOYO1 (5 nM). (b-c) Representative force-distance (FD) curves of the same DNA in the presence of (b) H4N, and (c) Ac-H4N. The insects in (b) and (c) show a zoomed-in view of the corresponding FD curves. (d) Box plot of condensation force generated by H4N and Ac-H4N. All the measurements were repeated using at least three independently prepared samples. Error bars represent the standard deviation from the mean.

### Molecular simulations show that acetylation reduces tail-DNA interactions due to hydrophobic collapse of H4 tails

To gain molecular-level insight into acetylation-induced remodeling of histone-DNA condensates and to dissect the role of histone tails in nucleosomal condensates, we carried out atomistic simulations of H4 tail-DNA mixtures (**Fig. 5**). In the simulations, a single DNA molecule was harmonically restrained at both ends and surrounded by multiple H4 tails. This setup models the local interactions of linker DNA with nearby H4 tails in densely packed chromatin (**Fig. 5a-b**). Atomistic simulations run over several microseconds show clearly that H4 acetylation induces hydrophobic collapse of tails, which in turn reduces tail-DNA interactions. Specifically, we find that the region surrounding H4 K16-Ac becomes the main center for hydrophobic self- and intra-chain interactions (**Fig. 5b-c**). This result is consistent with previous studies on isolated H4 tails and free energy calculations from simulations with H4-DNA (36, 38). These simulations, therefore, illustrate the collective effect of acetylation whereby unmodified H4 tails maximize DNA-tail interaction and likely exert greater condensation force, as we observed in experiments (**Figs. 1, 2, & 4**). Relative to unmodified H4, H4K16-Ac decreased the mean number of tail–DNA contacts from 17 to 12 per tail and increased the mean number of tail–tail contacts from 17 to 23 per tail, indicating a redistribution of contacts toward H4 self-association.

**Figure 5:**
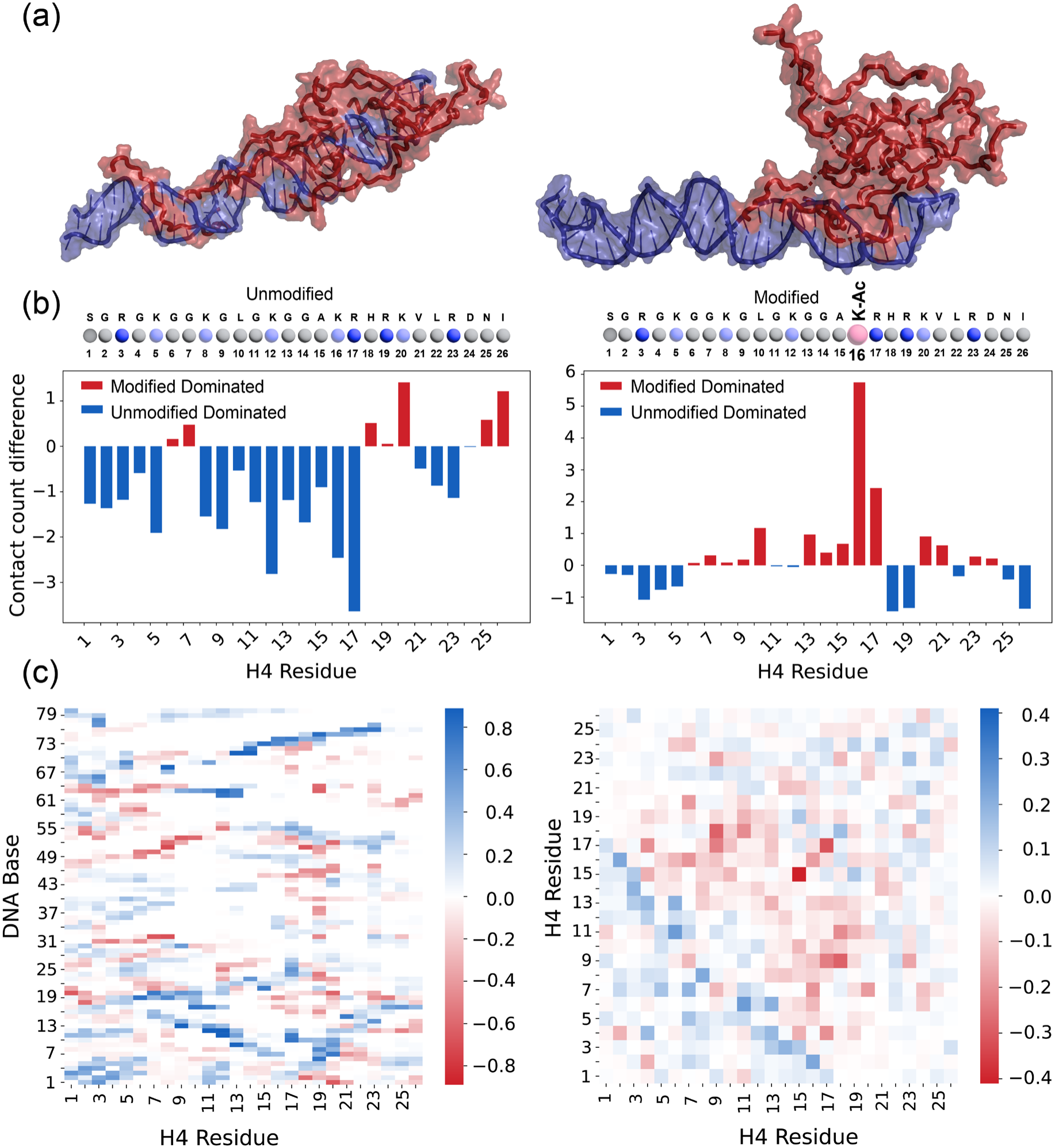
Simulations reveal how H4 Lys16 acetylation affects tail–tail interactions and hydrophobic collapse. (a) Representative simulation snapshots of the unmodified H4 tail (left) and the H4K16ac tail (right). (b) Differences in average tail-DNA interaction frequencies by residue (left) and average tail-tail interaction frequencies by residue (right) between modified and unmodified H4 tail. (c) Contact maps depict differences in all pairwise tail-DNA interaction frequencies (left) and all pairwise tail-tail interaction frequencies (right) between modified and unmodified H4 tail. In panels (b) and (c), red indicates more frequent interactions in the modified H4 tail system, while blue indicates more frequent interactions in the unmodified system.

To assess the large-scale impact of acetylation-induced hydrophobic collapse of H4 tails on thermodynamics and material properties of tail-DNA condensates, we carried out coarse-grained simulations (**Fig. 6a**). To ensure that coarse-grained simulations accurately reflect hydrophobic collapse observed in atomistic simulations, we have used the same acetylation-mimicking K-to-Q substitution used in the NCP samples. In previous atomistic simulations, the K-to-Q substitution was shown to approximate the effect of acetylation on the H4 tail ensemble (58). We find excellent agreement of R_g_ distributions from atomistic simulations by carrying out multiple K-to-Q substitutions and observing hydrophobic collapse at the coarse-grained level. Next, we use unmodified and modified H4 tails to quantify phase-diagrams using coarse-grained dsDNA, approximating each nucleobase with a single bead compatible with protein chain coarse-graining (see Methods). The coexistence simulations reveal that H4 tail hydrophobic collapse disrupts tail-DNA interactions, which substantially liquifies the condensed phase. Phase diagrams as a function of temperature and solution density indicate that H4 tail acetylation makes condensate formation thermodynamically less favorable, lowering the critical temperature from about 318 K to 299 K (**Fig. 6c**). By varying stoichiometry of tail peptide-to-DNA, we also demonstrate the re-entrant nature of H4 tail-DNA phase-separation, which shows a concentration-dependent nature of chromatin condensation forces (**Fig. S5**). We also carried out temperature-dependent viscosity calculations of unmodified and modified H4 tail-DNA condensates (**Fig. 6d**). In excellent agreement with experiments, we find that viscosity fits Arrhenius expression and predicts slightly higher flow activation energy for H4N than Ac-H4N (4.7 and 3.7 kJ/mol, respectively; **Fig. 6d**). Previously, we showed that the activation energy of peptide-nucleic acid condensates is often well-correlated with inter-chain dissociation energy, which in this case reinforces the idea that acetylation leads to more dynamic and fluid condensates where tails can slide and detached more readily from linker DNAs. This idea is further explored by computational quantification of viscoelastic moduli at fixed frequency (**Fig. 6e**). Consistent with our experiments reported in **Figure 2e-g**, these results reveal that acetylation indeed fluidizes the resulting condensates and affirm that H4 tail interactions through K16 play a key role in phase-separation through bridging interactions, which also is reflected in the resulting material properties.

**Figure 6:**
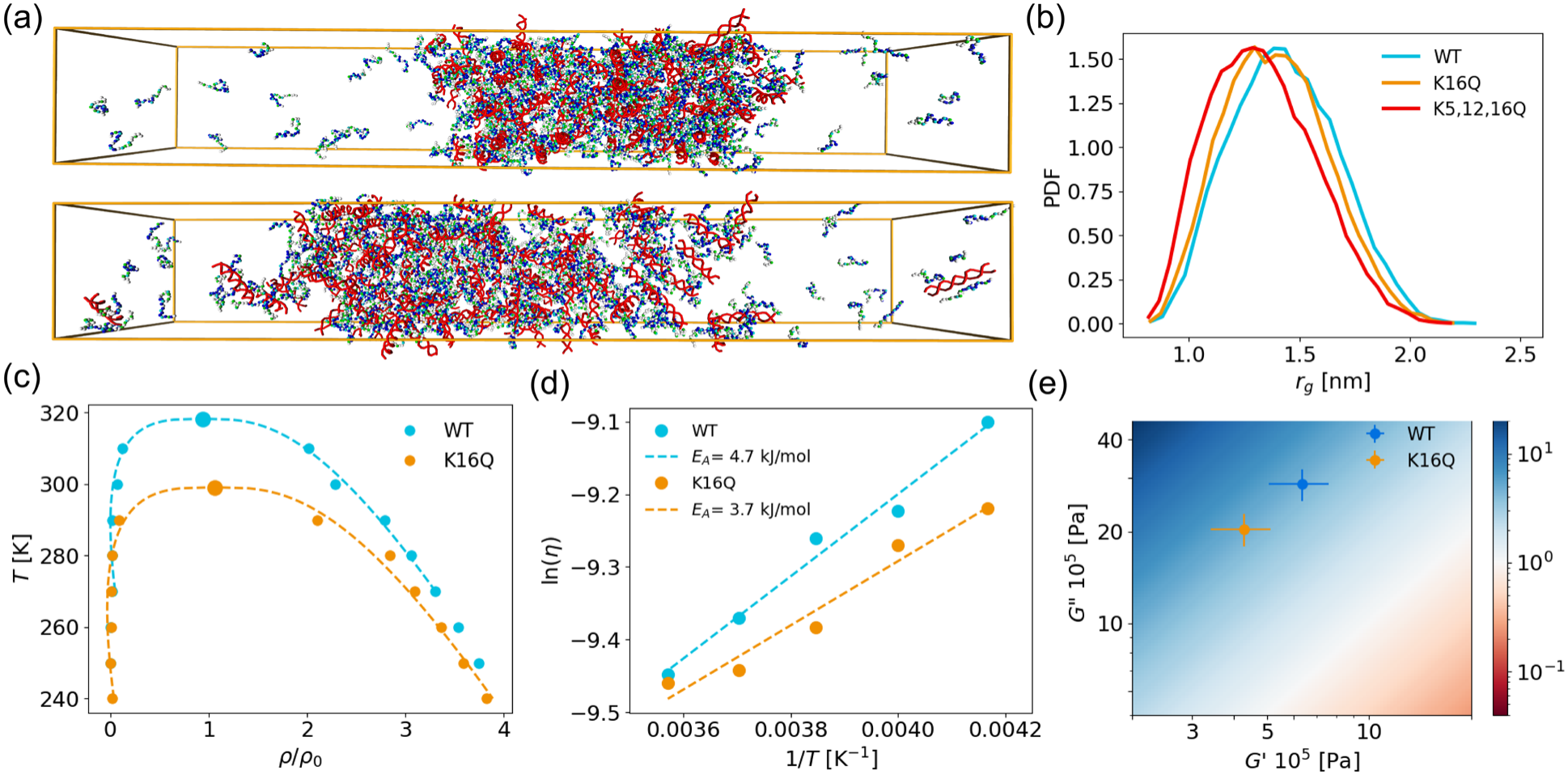
Thermodynamics and material properties of H4 tail-DNA condensates revealed through sequence resolved coarse-grained molecular simulations. (a) Snapshots of H4 tail-DNA condensate with bulk concentrations of 4.1 mM DNA and 16 mM H4 tail peptide at T = 290K, showing unmodified, wildtype (WT) H4 tail sequence (top) and its K16Q mutation (bottom). (b) Radius of gyration (r_g_) for a single H4 tail chain with various acetylation-mimicking mutations. (c) Phase diagram of H4 tail-DNA condensates with the same concentrations as (a), comparing WT H4 and the K16Q mutation. (d-e) Viscoelastic properties of H4 tail-DNA condensates with 21 mM DNA and 84 mM H4 at T = 290K, comparing WT H4 and the K16Q mutation. (d) Arrhenius plot of condensate viscosity as a function of temperature. (e) Viscoelastic moduli at frequency ω*=3300/*dt* and the loss tangent G”(ω)/G’ (ω) is represented by background color from viscous (blue) to elastic region (red). G”(ω)/G’ (ω) reaches its minimum at ω=ω*; *dt* represents the simulation timestep.

## Conclusion

Histone tails help drive phase separation of reconstituted chromatin, and the identity and position of basic residues in the H3 tail tune nucleosome condensate formation and viscosity (40, 59). Our measurements with model peptides show that sequence also sets the force generated during condensation of a single DNA molecule. Replacing lysine with arginine increased the condensation force without changing the peptide’s nominal charge, demonstrating that residue identity contributes to DNA condensation mechanics. The acetylation-mimicking H4K16Q substitution lowered the viscosity of nucleosome core particle condensates. In the minimal H4 tail–DNA system, site-specific H4K16 acetylation weakened the viscoelastic response of the condensates and reduced the force generated during condensation of an individual DNA molecule by more than half. Atomistic simulations suggest a molecular basis for these effects: acetylation shifted the balance of contacts from tail–DNA interactions toward tail–tail interactions.

Single-molecule force measurements can probe different aspects of protein–DNA condensation. Ahlawat et al.(52) estimated the forces required to rupture individual protamine-mediated bridges by stretching single-stranded DNA. Here, we measured the force generated as double-stranded DNA condensed during relaxation. Pairing this measurement with nanoscale rheology revealed the effect of H4K16 acetylation across scales, from the force generated as a single DNA molecule compacts to the collective viscoelastic response of the condensate.

The reduction in condensation force is consistent with the finding that H4K16 acetylation inhibits folding of reconstituted nucleosome arrays (18). Increased DNA accessibility in H4K16-hyperacetylated regions of the male Drosophila X chromosome suggests a possible functional consequence of this mechanical weakening (60). Measuring compaction forces and DNA accessibility in the same nucleosome arrays bearing site-specific H4K16 acetylation would test whether reduced condensation forces help make chromatinized DNA more accessible to transcriptional machinery.

## Methods

### Nucleosome core particle reconstitution and purification

Recombinant human histones were expressed and purified as previously described (61, 62). The following histone sequences were used: H2A (UniProt P0C0S8), H2B (UniProt P62807), H3 (UniProt Q71DI3 with C110A), and H4 (UniProt P62805). Briefly, histones were expressed from pET3a vectors in T7 Express lysY competent E. coli (New England Biolabs) or Novagen Rosetta 2(DE3) pLysS competent E. coli (Millipore Sigma). The H4 K16Q mutant was generated via Q5 site-directed mutagenesis (New England Biolabs). Histones were extracted from inclusion bodies and purified under denaturing conditions using sequential Q-Sepharose Fast Flow resin (GE Healthcare) and SP-Sepharose Fast Flow resin (GE Healthcare) or Proteindex IEX-CM Agarose 6 Fast Flow resin (Marvelgent Biosciences Inc), with salt elution of the cation exchangers. Purified histones were then exchanged into H_2_O with 1 mM β-ME via extensive dialysis. Histones were stored lyophilized at -20 °C. Histones were validated using ESI mass spectrometry (Finnigan LTQ, Thermo Electron Corporation, San Jose, CA).

147-bp Widom 601 DNA (ATCGAGAATC CCGGTGCCGA GGCCGCTCAA TTGGTCGTAG ACAGCTCTAG CACCGCTTAA ACGCACGTAC GCGCTGTCCC CCGCGTTTTA ACCGCCAAGG GGATTACTCC CTAGTCTCCA GGCACGTGTC AGATATATAC ATCCGAT) was amplified and purified as previously described (61, 62). Briefly, a plasmid containing 32 repeats of the Widom 601 sequence was amplified in NEB 5-alpha competent E. coli (New England Biolabs) grown in 2xYT (BD Difco). The plasmid was purified via alkaline lysis followed by phenol-chloroform extraction. EcoRV-HF (New England Biolabs) digestion was used to release the 147-bp fragments, which were separated from vector via PEG precipitation and subsequently purified via chromatography with HiTrap DEAE Fast Flow columns.

NCPs were reconstituted and purified largely as previously described (62, 63). Briefly, histones were refolded as H3/H4 tetramer and H2A/H2B dimer or H2A/H2B/H3/H4K16Q octamer for unmodified and H4 K16Q NCPs, resectively. Histones were refolded by dialysis from denaturing conditions into 2 M KCl. Refolded histones were purified via gel filtration chromatography with a HiLoad 16/600 Superdex 200 column (Cytiva). To reconstitute NCPs, purified, refolded histones and DNA were mixed at ratios of 1:1:2 DNA:tetramer:dimer or 1:1:0.2 DNA:octamer:dimer for unmodified or H4 K16Q NPCs, respectively, and desalted via dialysis against a decreasing exponential salt gradient. NCPs were purified using a 10-40% sucrose gradient formed and fractionated using a Gradient Station (BioComp). NCP quality was assessed from the sucrose gradient profile along with 18% SDS and 5% native polyacrylamide gel electrophoresis.

### Phase separation of NCPs and temperature controlled microscopy

To make NCP condensates, required volume of NCPs from stock were added to buffer (20 mM MOPS, 0.1 mM EDTA, 150 mM KCl, 2 mM MgCl_2_) and mixed gently by pipetting. 5 μl of the sample was pipetted on a coverslip and sandwiched by glass slide separated by double sided tape and sealed with mineral oil to prevent any evaporation.

The details of temperature-controlled microscopy are described elsewhere (64). In brief, the sample was placed inside custom made temperature-controlled stage (Instec) sitting on Zeiss Primovert microscope equipped with a 40× air objective and Blackfly S camera (Teledyne FLIR). The temperature was varied at a rate of 2 °C/min in both the cooling and heating cycles and measured using a K-type thermocouple probe. Videos were acquired at a frame rate of 1 frame/sec using micromanager.

### Turbidity measurements

Samples were prepared in a tube by mixing 200 µM unmodified or K16-acetylated H4 tail peptide with varying DNA concentrations for measuring the solution turbidity at different DNA-peptide ratios. Solution turbidity at 350 nm as a function of NaCl concentration for unmodified and K16-acetylated H4 tail peptides was measured at a fixed peptide-to-DNA ratio of 1:1. All measurements were performed in buffer containing 50 mM NaCl, 10 mM MOPS, and 1 mM EDTA. For the measurements, the prepared samples were placed on a UV-Vis spectrophotometer (NanoDrop 1C), and the solution turbidity at 350 nm was measured for three independent samples. Before measuring the turbidity of peptide-DNA samples, the instrument was blanked using the experimental buffer. The values of the turbidity were averaged for each mixing ratio and salt concentration, and the error was estimated as half the range of experimentally measured values. For fluorescence imaging, DAPI was added to samples prepared under each turbidity measurement condition to a final concentration of 0.01 mg/mL.

#### Video particle tracking

The required volume of NCPs from stock was mixed in a solution containing 1 µm carboxylate beads and buffer (20 mM MOPS, 0.1 mM EDTA, 150 mM KCl, 2 mM MgCl_2_) and mixed thoroughly. The sample was sealed for microscopy as described in the above section. The sandwiched sample was placed on the temperature-controlled stage (Instec) sitting on Zeiss Primovert microscope equipped with a 40× air objective and a Blackfly S camera (Teledyne FLIR). The measurement temperature ranged from 15 °C to 35 °C with an interval of 5 °C. We started with the lowest temperature, and at each temperature value, the sample was allowed to equilibrate for an hour. At each temperature, the motion of carboxylate beads was tracked by recording a video of 1000 frames with an exposure time of 100 ms.

The detailed analysis framework for the temperature-controlled VPT nanorheology can be found in our previous work (44, 54, 65, 66). Movies of condensates containing diffusing polystyrene particles at different temperatures were processed first using Fiji-ImageJ software (67). Each movie contained about 2000 frames. The particles were tracked using the TrackMate software plug-in in Fiji (68). In particle tracking, intensity filters were used to exclude any particle aggregates from tracking. The extracted trajectories were corrected for drifting by subtracting the center of mass, which was calculated using the velocities of particles in the following way

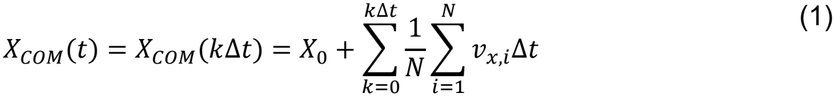

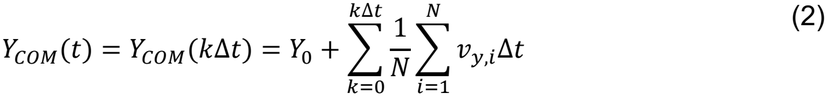

Where *k* is the frame number, Δ*t* is the frame time, and *N* is the number of particles per frame. After correcting the trajectories for drifting, the mean squared displacement (MSD) was calculated

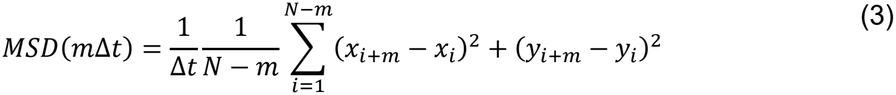

Where *m* is the lagtime in frames. The MSD was then fitted using

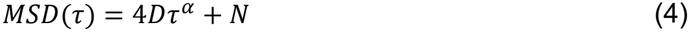

To obtain the diffusion coefficient *D* of the particles. For all the system, we insured that the value of the diffusivity exponent *α* is equal to 1 by choosing appropriately long frame time to ensure measuring the terminal viscous behavior. The diffusion coefficient is then converted to viscosity via the Stokes-Einstein equation

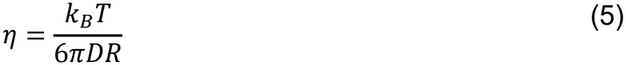

Where *R* is the radius of the particles and *T* is the temperature of the sample.

Viscosities of unmodified H4 and H4 K16toQ condensates were calculated at different temperatures. The viscosities are expected to decay exponentially with increase in temperature according to the Arrhenius law of viscosity (69)

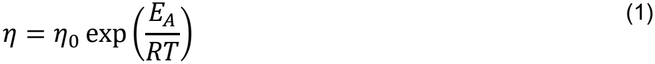

Where *η*_0_ is the pre-exponential entropic factor, *E*_*A*_ is the flow activation energy, *R* is the universal gas constant, and *T* is the temperature. Taking the natural logarithm of both sides of this equation yields

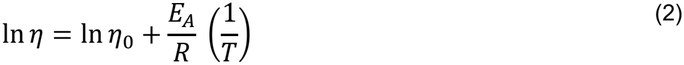

We plotted the natural log of viscosity against 1/*T* and fitted the data with a straight-line equation *y* = *mx* + *b*. The slope of the straight line is 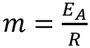, from which we calculated the flow activation energy. These experiments were repeated three times, and the average value of the activation energy was reported. The error was taken as the standard deviation.

#### Passive micro-rheology using optical tweezers (pMOT)

Required volume of H4-tail peptide and DNA were mixed in buffer containing 1 µm carboxylate beads. The mixture was placed on 18 x 18 mm microscope coverslip and covered with 75 × 25 × 1 mm thick microscope glass slide, creating a well using double-sided tape. The sample was sealed with mineral oil to prevent evaporation over time. The sample was placed on the correlative optical-tweezer and confocal microscopy setup (LUMICKS, C-Trap™) and allowed to equilibrate for 30 mins. The optical trap was used to trap beads inside the condensates with 0.5 - 1 % power. The trapped beads were tracked for 20 mins using the bright field camera at a frequency of 500 Hz.

The analysis framework for the pMOT data is described in detail elsewhere (49, 54). The output of the pMOT experiments are two dimensional trajectories of trapped particles within condensates. These trajectories are analyzed to calculate the complex modulus of the condensate as a function of frequency *ω*

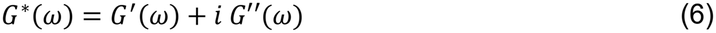

Where *G*′ and *G*″ are the frequency-dependent elastic and viscous moduli, respectively. Briefly, the trajectories are first detrended using a spline based detrending algorithm to remove long time drift of the trajectories. Next, each component (X and Y) of the trajectory are treated separately. For each one dimensional trajectory (X or Y), we obtain the trap stiffness using the equipartition theorem

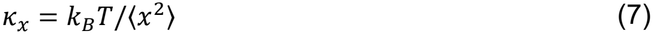

Where *κ*_*x*_ is the optical trap stiffness in the x direction, *T* is the temperature in Kelvin, and *k*_*B*_ is the Boltzmann constant. Next, a normalized autocorrelation function *g*(*τ*) is calculated. The autocorrelation function value at *τ* = 0 is extrapolated using a spline algorithm. The autocorrelation function is then transformed into the frequency domain *ĝ*(*ω*) using a discrete Fourier transform algorithm (70)

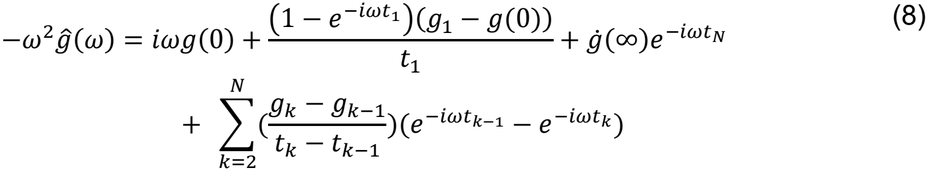

Lastly, the complex modulus is calculated using

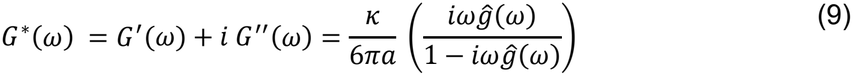

Where *a* is the radius of the particle (0.5 µm). For each trial, we extract two sets of *G*′ and *G*″ values for each frequency. The total number of *G*′ and *G*″ sets are ∼25-30 sets for ∼12-15 condensates. Finally, at each frequency, we average the values of *G*′ and *G*″ and report the final value. The error is calculated as the standard deviation.

#### Single molecule DNA tethering

Single molecule experiments were performed using commercially available C-trap LUMICKS system equipped with confocal microscopy and microfluidics uFlux setup. The microfluidics setup consists of five channel flow cell and a pressure box. Three of the five channels of the flow cell are separated by laminar flow and other two are physically isolated as shown in the schematic (Fig. 3a). Channel 1 was dedicated to flow streptavidin coated polystyrene beads (radius 4.38 µm), channel 2 for biotinylated λ-DNA, channel 3 for buffer and channel 4 for peptide. All the three components were diluted in TE buffer (10 mM Tris-HCl pH 7, 1 mM EDTA pH 8). Two identical beads were trapped using the optical trap and moved to channel 2. The position of Trap 2 was fixed while Trap 1 was moved towards and away from Trap 2 to fish for DNA. The trapped DNA was moved to the channel containing buffer and the presence of single dsDNA was confirmed using built-in worm-like chain model. Trapped DNA in stretched condition (16 µm) was then moved to channel 4 containing 100 µM of H4N or Ac-H4N in TE buffer. For the visualization of condensates on DNA, 5 nM YOYO-1 was added along with the peptide and buffer in Channel 4. For FD measurements, stretched DNA (16 µm) was taken to channel 4 and trap 1 oscillated between 12 µm to 16.5 µm from trap 2. The force as a function of the inter-trap distance was recorded during successive stretching and relaxation cycles to generate force–distance (FD) curves.

#### All-atom simulations of H4 tail co-condensation with single DNA

All of the explicit solvent and ion atomistic simulations were conducted on A100 GPU compute nodes using the OpenMM library v.7.5 (71, 72). PeptideBuilder (73) was used for generating initial PDB structures for both the wildtype and modified H4 histone tails, each with uncapped terminal residues. The modification of the histone tails involved acetylating the primary amine group of the LYS16 residue, effectively neutralizing the lysine side chain’s positive charge. A 40-base-pair random DNA strand was generated with X3DNA (74-76), and Packmol (77) was used to insert 9 H4 histone tails and a single DNA strand into each simulation box. The wildtype system contained nine wildtype H4 histone tails, while the modified system included nine acetylated H4 histone tails, each packed with the DNA strand. We employed a modified amber99SB force field (78, 79) for the histone tails and DNA. The only force field modification was the addition of parameters to define the acetylated lysine residue (ACK) for the post-translational modification, which was adapted from the amber (parm99) force field (80). The system was then solvated with the TIP3P water model (81), and NaCl was added to achieve a physiological salt concentration of 100 mM and neutralize the system’s overall charge. After solvation, the DNA ends within each box were constrained in OpenMM to maintain an extended configuration, allowing histone tails to condense onto it when energetically favorable. Each system underwent energy minimization and equilibration in the NVT ensemble for 100 ns using 2 fs integration time step with Langevin Middle Integrator. This equilibration phase was then followed by a production run in the NPT ensemble for over 3 microseconds. OpenMM’s Langevin Middle Integrator and Monte Carlo barostat were used to maintain a constant temperature of 300 K and pressure of 1 atm throughout the simulations. An in-depth atomistic contact analysis was subsequently performed with ProLif (82) to quantify H4 histone interactions and condensation on the DNA.

#### Coarse-grained molecular simulations of H4 tail with DNA fragments

We have employed a one-bead hydrophobicity scale (HPS) model (83) to calculate the phase diagram, viscosity and activation energies of H4 tail-DNA co-condensates. The two-component system comprises double-strand DNA and H4 peptides with 40 and 26 beads, respectively. The beads in the DNA chain represent adenine-base (A) and thymine-base (T) nucleotides, and the beads in the peptide represent amino acids in H4 tail. The non-bonded interactions between residues *i,j* are modeled via the Ashbaugh-Hatch potential, and salt-screened electrostatic interactions are modeled via the Debye-Huckel potential:

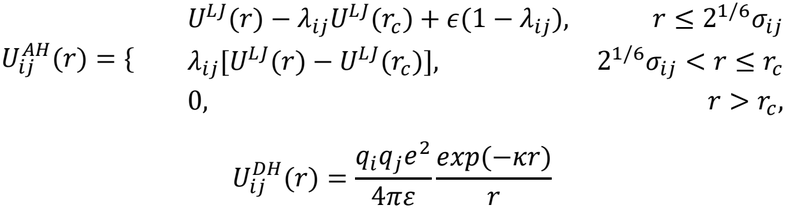

where *ϵ* = 0.8368 kJ/mol, *r*_*c*_ = 4 nm, and *U*^*LJ*^ is the Lennard-Jones potential *U*^*LJ*^(*r*) = 4*ϵ*[(*σ*_*ij*_/*r*)^12^− (*σ*_*ij*_/*r*)^6^] . *σ*_*ij*_ = (*σ*_*i*_ + *σ*_*j*_)/2 and *λ*_*ij*_ = (*λ*_*i*_ + *λ*_*j*_)/2 are arithmetic averages of monomer size and hydrophobicity value, respectively. The pair potential with *λ* = 0 consists of only the repulsive term equivalent to the Weeks-Chandler-Andersen functional form (84). We use *σ* values of amino acids from van der Waals volumes (85), and *λ* values of amino acids from the recently proposed CALVADOS 2 parameters (86). We use *σ* and *λ* of nucleotides from (87). In the Debye-Huckel potential, *q* is the charge number of particles, and 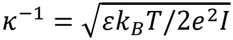 is the Debye length. In our simulations, the ionic strength of the electrolyte *I* = 0.1 nm^−3^. The temperature-dependent dielectric constant used in our simulations has the following empirical relation: *ε* (*T*)/ *ε*_0_ = 5321/*T* + 233.76 − 0.9297*T* + 1.41710 × 10^−3^*T*^2^ − 8.29210 × 10^−7^*T*^3^ All coarse-grained beads are connected via bonded interactions modeled by harmonic potentials 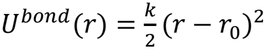 where *k* = 1000 kJ/mol/nm^2^, r_0_ = 0.5 nm for DNA and *r*_0_ = 0.38 nm for peptide. In dsDNA, there are additional base pair interactions and stacking interactions between adjacent base-pair groups. The base pair interaction is represented by a repulsive Morse potential *U*_*bp*_ = *Dexp*(−*α*(*r* − *l*_0_)) with *D* = 472 kJ/mol, *α* = 2.876 nm^−1^ and *l*_0_ = 1.243 nm. The stacking interaction is modeled using a Lennard-Jones potential, characterized by *ϵ* = 49.2 kJ/mol, *σ* = 0.2938 nm, and a cut-off distance *r*_*c*_ = 5.65 nm.

We have applied OpenMM (v7.7) for H4 tail-DNA condensate simulations. We run single-chain simulations of H4 tail and its mutations for calculating their radius of gyration. The timestep of these and the following simulations is fixed at 0.01 ps. There are 5 × 10^7^ steps and the configurations are recorded every 200 steps.

We also performed coexistence simulations in a slab geometry at different *T* for characterizing their phase diagrams. The number of dsDNA was set at *N*_*DNA*_ = 100. The number of H4 tail peptides was set around *N*_*H*4_ = 300 − 600. These simulations were carried out at each *T* for a duration of 5 × 10^7^ steps, and the dense phase and dilute phase concentrations were computed based on the last 3 × 10^7^ steps of the simulation trajectory. We estimated the critical temperatures by fitting the phase diagram using the law of coexistence densities and the critical densities by assuming the law of rectilinear diameter holds.

We run condensate simulations in a cubic box for viscosity measurement. The number of dsDNA was set at *N*_*DNA*_ = 100. The number of H4 tail peptides was set around *N*_*H*4_ = 400 − 500 to keep the approximate charge neutrality of the co-condensates. The total number of the CG monomers was kept at about 2 × 10^4^ to eliminate the finite-size effect. The initial length of the cubic box was set at 40 nm, which is much larger than the equilibrium size. The box was then shrunk in the subsequent *NPT* simulations. After energy minimization, we used the *NPT* ensemble with a timestep 0.01 ps, to equilibrate all systems using additional 5 × 10^7^ steps. Finally, we fix the box size as the average volume in *NPT* simulations and carry out additional *NVT* simulations for 1 × 10^7^ steps.

By the Green-Kubo (GK) relation, the shear stress relaxation modulus *G*(*t*) can be determined by computing the autocorrelation of any of the off-diagonal components of the stress tensor. A more accurate expression can be obtained as our isotropic system (88, 89)

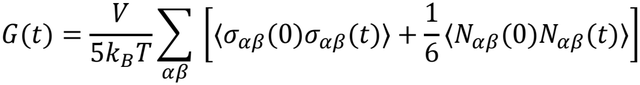

where *N*_*αβ*_ = *σ*_*αα*_ − *σ*_*ββ*_ is the normal stress difference and the summation contains (*αβ* = *xy, yz, xz*). Then, the shear viscosity can be straightforwardly calculated by integrating the shear stress relaxation modulus in time. To avoid the typical noisy nature of *G*(*t*) at long time scale, we fitted *G*(*t*) to a series of Maxwell modes *G*_*M*_ (*t*) = *Σ*_*m*_*G*_*m*_*exp*(−*t*/*τ*_*m*_) which are equidistant in logarithmic time (89, 90). Therefore, viscosity is obtained by

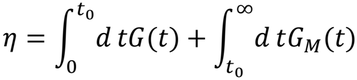

The division time *t*_0_ is chosen so that all intra-molecular oscillations of *G*(*t*) have decayed, and the function becomes positive after *t*_0_.

## Acknowledgments

The Morrison Lab thank Drs. Catherine Musselman, Karolin Luger, and Michael Poirier for providing histone plasmids.

## Author contributions

P.R.B. conceived the project. P.R.B., D.A.P., and E.A.M. designed the study, acquired funding, and supervised the research. E.H. prepared the nucleosome samples. R.G., A.S., K.S., S.Y., W.B., T.K., I.A., and J.L.B. performed the research and analyzed the data. R.G., A.S., J.L.B., P.R.B., and D.A.P. visualized the data. P.R.B. and A.S. wrote the manuscript with contributions from R.G., D.A.P., and E.A.M.

## Data Availability

All data needed to evaluate the conclusions in the paper are present in the paper and/or the Supplementary Materials.

## Code Availability

Codes for nanorheology are available via GitHub at https://github.com/BanerjeeLab-repertoire.

## Generative AI use

The authors used ChatGPT (OpenAI) to improve the clarity of selected passages in the manuscript. The authors reviewed and approved all text edited with generative AI and take responsibility for the final manuscript.

