## Supplementary Information for "Histone H4 tail-DNA condensates show acetylation-dependent viscoelastic coupling to single DNA mechanics"

Table S1. List of peptides and DNA used in the study

| Peptide/ DNA | Sequence |
| --- | --- |
| H4N | SGRGKGGKGLGKGGAKRHRKVLRDNI |
| Ac-H4N | SGRGKGGKGLGKGGA(K-Ac)RHRKVLRDNI |
| $(KGKGG)_5$ | KGKGGKGKGGKGKGGKGKGGKGKGGC |
| $(RGRGG)_5$ | RGRGGRGRGGRGRGGRGRGGRGRGGC |
| $(RGYGG)_5$ | RGYGGRGYGGRGYGGRGYGGRGYGGC |
| Widom 601 | ATCGAGAATC CCGGTGCCGA GGCCGCTCAA TTGGTCGTAG ACAGCTCTAG CACCGCTTAA ACGCACGTAC GCGCTGTCCC CCGCGTTTTA ACCGCCAAGG GGATTACTCC CTAGTCTCCA GGCACGTGTC AGATATATAC ATCCGAT |

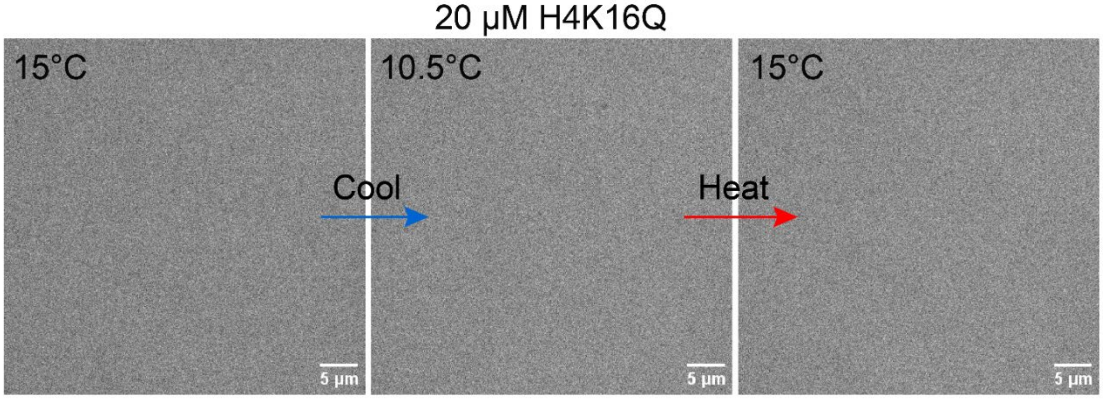


**Figure S1. Temperature-dependent phase separation of H4 K16Q variant of NCP**. Representative bright-field micrographs of 20 μM H4 K16Q NCPs in buffer containing 20 mM MOPS, 0.1 mM EDTA, 150 mM KCl, and 2 mM $MgCl_2$. No condensates were observed under these conditions.

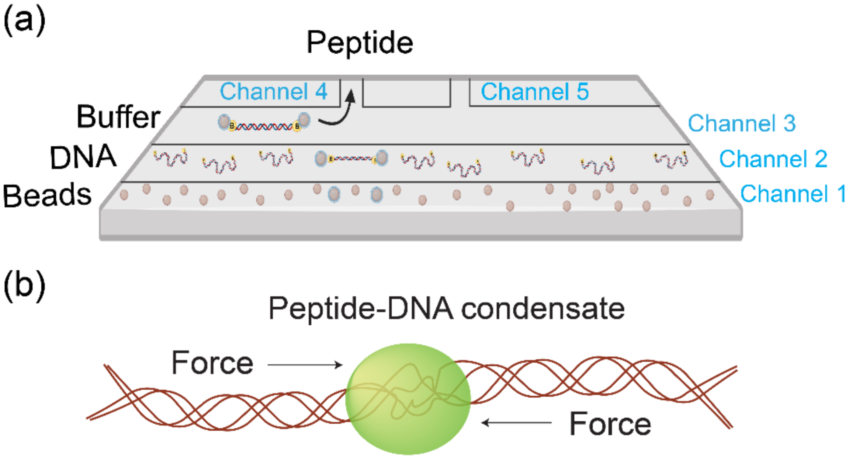


**Figure S2. Experimental setup for single-molecule mechanosensing (SMM).** (a) The assay was performed in a microfluidic flow cell with four laminar flow channels. Streptavidin-coated beads were optically trapped in channel 1 and transferred to channel 2 to capture a biotinylated λ-phage DNA molecule between the beads. The tether was then moved to channel 3 for force calibration. Its force–extension curve was compared with the worm-like chain model to verify that a single DNA molecule was tethered. The DNA was held under tension while being transferred to channel 4, which contained cationic polypeptides. (b) The optical tweezers measured the force generated as the polypeptides co-condensed with the DNA during relaxation.

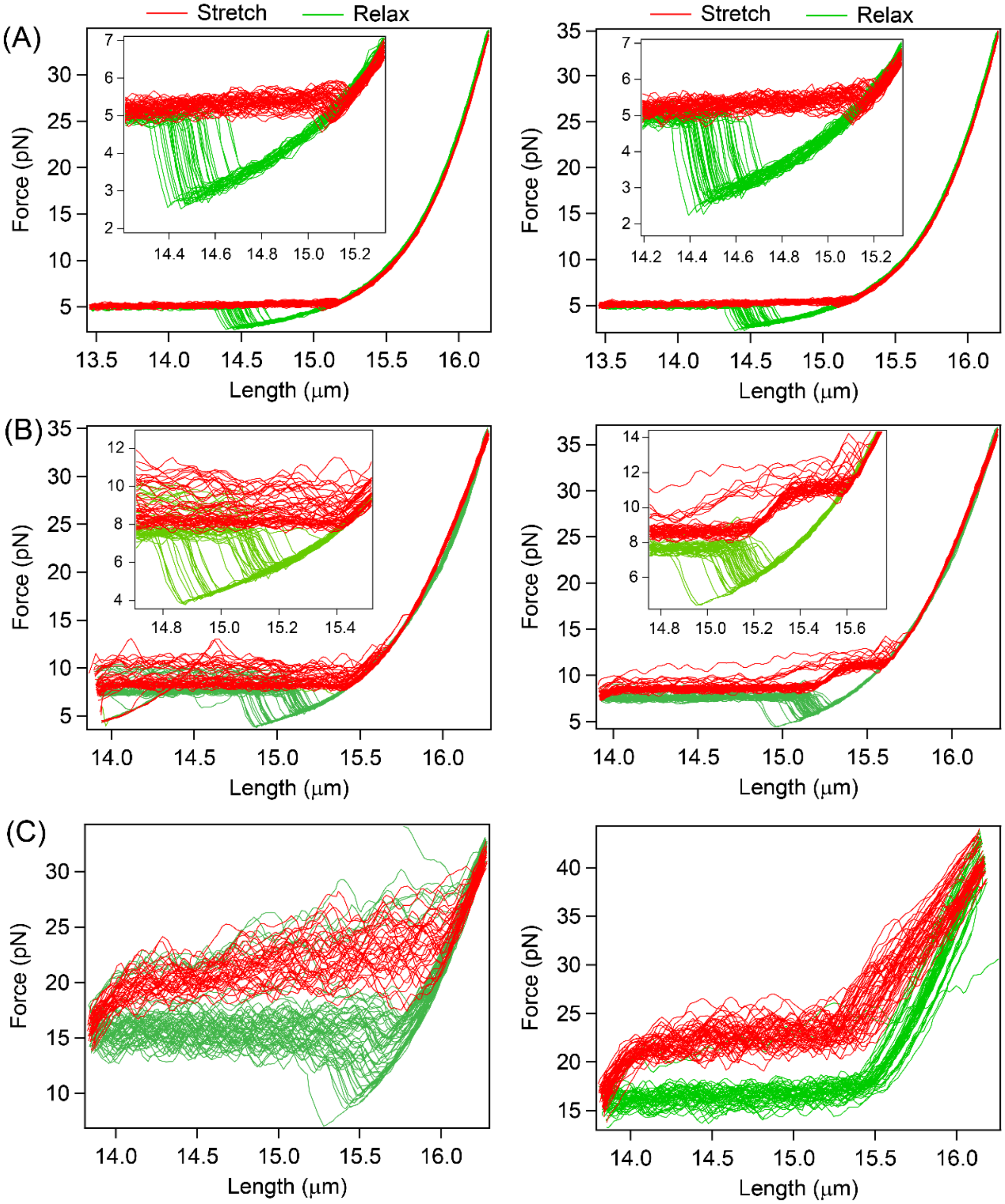


**Figure S3. Condensation force of DNA in the presence of peptides with differential sticker strengths.** Force–distance (F–D) curves for two individual λ-phage DNA molecules, each distinct from the molecule shown in Fig. 3 in the main text, in the presence of (A) $(KGKGG)_5$, (B) $(RGRGG)_5$, and (C) $(RGYGG)_5$, respectively. The data shown here signify the reproducibility of the condensation forces observed over three different λ-phase DNAs in the presence of these peptides. The insets in (A) and (B) shows a zoomed-in view of the F-D curves.

Table S2. Condensation forces and the DNA lengths at which condensation and decondensation events were observed in the presence of 400 μM peptides.

| Peptide | $F_{con}$ (pN) | $d_{con}$ (μm) | $d_{decon}$ (μm) |
| --- | --- | --- | --- |
| $[KGKGG]_5$ | 4.89 ± 0.13 | 14.34 ± 0.15 | 14.58 ± 0.08 |
| $[RGRGG]_5$ | 7.31 ± 0.42 | 14.85 ± 0.21 | 15.42 ± 0.12 |
| $[RGYGG]_5$ | 16.16 ± 0.89 | 15.32 ± 0.46 | 15.68 ± 0.21 |

**Table S2.** The force-extension profiles of the λ-phase DNA in the presence of 400 μM peptides ($[KGKGG]_5$, $[RGRGG]_5$, $[RGYGG]_5$) were used to estimate the condensation forces and the corresponding lengths of the DNA at which condensation and the de-condensation events occurred.

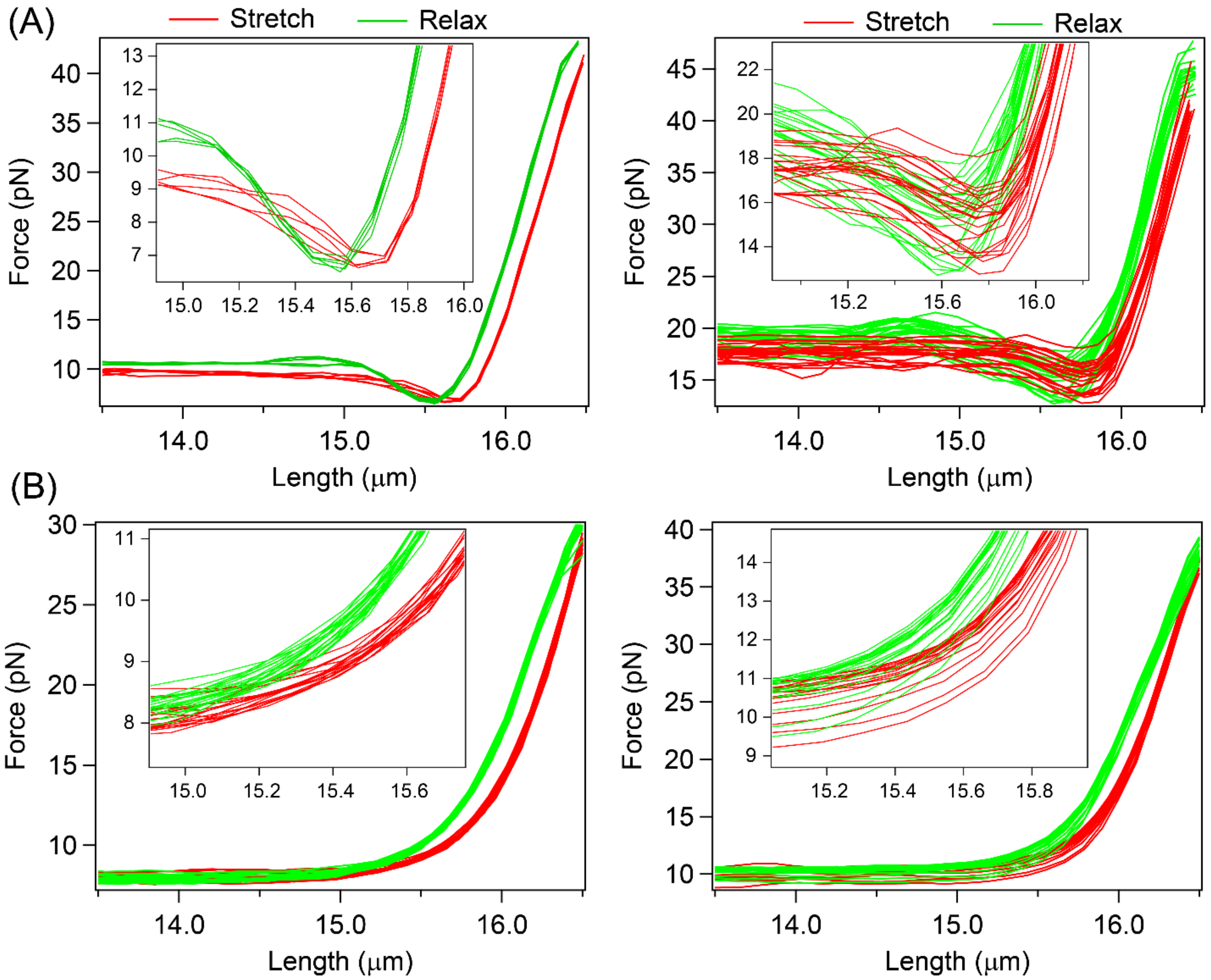


**Figure S4. Effect of acetylation on the force generated by histone tail-DNA condensation.** Force–distance (F–D) curves for two individual λ-phage DNA molecules, each distinct from the molecule shown in Fig. 4 in the main text, in the presence of (A) H4N and (B) Ac-H4N, respectively. The data shown here signifies the reproducibility of the condensation events observed over three different λ-phase DNAs in the presence of H4N and Ac-H4N peptides. The inset in (A) and (B) show a zoomed-in view of the F-D curves.

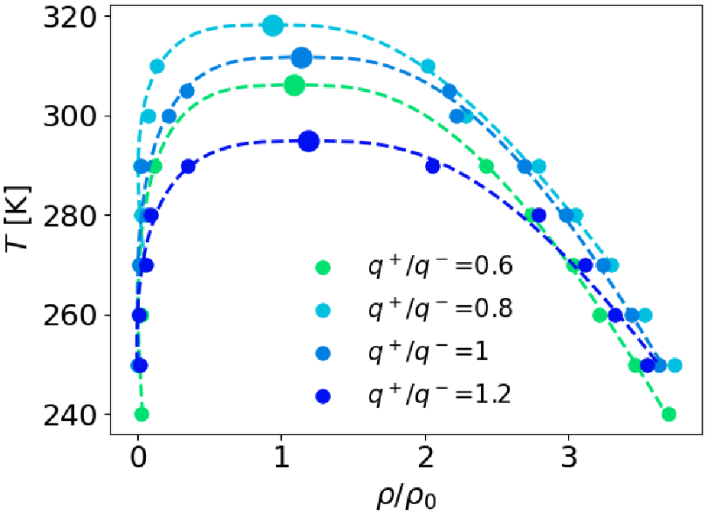


**Figure S5. Simulated phase diagram of H4 tail–DNA condensates.** The H4 tail-to-DNA charge ratio was varied by changing the number of H4 tail peptides while holding the amount of DNA constant.

### Supplementary videos

1. $T_{cloud}$ and $T_{phase}$ quantified from a video showing the temperature-dependent reversible phase-separation of 20 µM wild-type (WT) NCP in a buffer containing 20 mM MOPS, 0.1 mM EDTA, 150 mM KCl, and 2 mM $MgCl_2$.

2. $T_{cloud}$ and $T_{phase}$ quantified from a video showing the temperature-dependent reversible phase-separation of 20 µM H4K16Q variant of NCP in a buffer containing 20 mM MOPS, 0.1 mM EDTA, 150 mM KCl, and 2 mM $MgCl_2$.

3. Temperature-dependent microscopy of 40 µM H4K16Q variant of NCP in a buffer containing 20 mM MOPS, 0.1 mM EDTA, 150 mM KCl, and 2 mM $MgCl_2$ shows that it does not undergo phase separation at this concentration.
